# Data-driven guidelines for high-quality CUT&Tag experiments

**DOI:** 10.64898/2026.12.10.773148

**Authors:** Mengxue Tian, Qingying Chen, Shengen Shawn Hu, Chongzhi Zang

**Affiliations:** Department of Genome Sciences, University of Virginia, Charlottesville, VA 22908, USA; Department of Biochemistry and Molecular Genetics, University of Virginia, Charlottesville, VA 22908, USA; UVA Comprehensive Cancer Center, University of Virginia, Charlottesville, VA 22908, USA

**Author notes:** Correspondence should be addressed to (SSH) or (CZ).

**Keywords:** CUT&Tag, ChIP-seq, chromatin profiling, epigenomics, study design

## Abstract

**Background/Objectives:** Accurate genome-wide profiling of transcription factor binding and histone modifications is essential for studying chromatin and transcriptional regulation. CUT&Tag has emerged as a sensitive, low-input alternative to ChIP-seq, offering opportunities to investigate epigenetic landscapes. While CUT&Tag data have been increasingly generated by the community, comprehensive guidelines for optimal experimental design, quality control, and data analysis remain limited.

**Methods:** Here, we analyzed public CUT&Tag and ChIP-seq datasets covering these target classes to evaluate how experimental and analytical strategies should be selected according to the target being profiled and the biological question being addressed.

**Results:** We found that sequencing-depth requirements varied substantially across targets and analytical readouts. Promoter-associated chromatin features achieved substantial signal recovery at relatively modest sequencing depths, whereas broad histone modifications continued to benefit from deeper sequencing for signal enrichment, peak detection, and genomic coverage. For CTCF, deeper sequencing continued to recover motif-containing peaks even when FRiP showed little further increase. Although CUT&Tag and ChIP-seq identified substantially overlapping genomic regions, each assay detected distinct peak populations with differences in recurrence, motif enrichment, and genomic localization. Furthermore, cross-assay concordance depended on data representation: peak overlap was primarily associated with cell-type-specific chromatin landscapes, whereas quantitative signal intensity was strongly influenced by assay technology.

**Conclusions:** Our findings provide guidance on choosing sequencing depth, quality metrics, and analysis strategies for CUT&Tag according to the target being profiled and the biological question being asked.

## Introduction

Epigenetic mechanisms regulate gene expression and cell identity by altering chromatin states without changing DNA sequence. Profiling transcription factor binding and histone modifications across cell types is important for understanding how gene regulatory programs are established and altered in health and disease(1–4). Transcription factor binding is commonly used to identify regulatory protein occupancy at genomic loci. Histone modifications provide information about chromatin states associated with promoters, enhancers, transcribed regions, and repressive domains(4, 5). Because these features represent biologically distinct chromatin-associated signals, accurate profiling requires both reliable experimental assays and appropriate computational analysis.

Chromatin immunoprecipitation followed by sequencing (ChIP-seq) has been the most widely used sequencing-based assay for mapping transcription factor binding and histone modifications since its early development(6, 7). Numerous individual studies and large-scale consortia, including ENCODE(3) and Roadmap Epigenomics(4), have generated extensive ChIP-seq datasets that serve as reference resources for gene regulation and epigenome annotation. These efforts have also led to widely used experimental and computational standards for ChIP-seq data quality assessment(3, 4, 8). However, ChIP-seq requires chromatin fragmentation, immunoprecipitation, and relatively large amounts of starting material. Its performance is also affected by antibody quality, chromatin digestion, sequencing depth, and downstream analysis choices(8, 9).

To overcome the limitations of ChIP-seq, a series of in situ antibody-tethered chromatin profiling assays has been developed. CUT&RUN uses protein A-fused MNase to release antibody-targeted chromatin fragments, whereas CUT&Tag uses antibody-tethered Tn5 transposase to cleave and tag DNA in situ, enabling efficient profiling from low-input samples and single cells(10–12). Since its introduction, CUT&Tag-based strategies have rapidly expanded beyond conventional bulk profiling. For example, streamlined and automated CUT&Tag protocols have improved the efficiency and scalability of bulk or low-input profiling(12, 13). Other CUT&Tag-based methods have extended the assay to chromatin accessibility mapping(14), low-cell linear-amplified profiling(15), protein-directed chromatin interaction mapping(16), joint histone modification and DNA methylation profiling(17), and FFPE-compatible profiling(18). In parallel, single-cell and multimodal methods have extended CUT&Tag to single-cell chromatin profiling by scCUT&Tag(19, 20) and surface-protein-coupled scCUT&Tag-pro(21); joint chromatin-transcriptome profiling by CoTECH(22), Paired-Tag(23), and Droplet Paired-Tag(24); multifactorial chromatin profiling by multi-CUT&Tag(25), CUT&Tag2for1(26), MulTI-Tag(27), NTT-seq(28), and nano-CUT&Tag(29); and spatially resolved histone modification mapping by spatial-CUT&Tag(30). Together, these developments have made CUT&Tag-based profiling applicable to many experimental settings. They also make study design more complicated: the same assay, sequencing depth, and analysis workflow may not be equally appropriate for different targets, sample types, and biological questions.

A practical question for chromatin profiling is how assay and analysis choices should be matched to the signal being measured. Different transcription factors and histone marks can show very different genomic distributions and signal patterns. Sequence-specific transcription factors such as CTCF are typically detected as sharp, motif-associated binding events, whereas histone modifications occupy diverse genomic contexts: H3K4me3 is usually enriched at active promoters(5); H3K27ac and H3K4me1 are commonly used to annotate active and primed enhancer regions, respectively(31, 32); H3K36me3 is enriched across actively transcribed gene bodies(5); and H3K27me3 and H3K9me3 are associated with broad repressive chromatin domains(5, 33). Such target-dependent signal patterns can affect the sequencing depth required to recover enriched regions, the behavior of quality-control metrics such as FRiP (Fraction of Reads in Peaks), and the agreement between assays (CUT&Tag and ChIP-seq) or between results generated by different analysis strategies(8, 33).

The computational analytical strategy is especially important because the same sequencing data can lead to different results depending on how enriched regions and signal intensity are summarized. Peak calling is commonly used to summarize enriched regions, but peak callers, such as MACS2(34), SICER2(35), and SEACR(36), were originally developed under different assumptions and may perform differently for different types of transcription factor binding and histone modification signals. Quality metrics such as FRiP score, peak number, motif enrichment, signal coverage, and replicate concordance capture different aspects of data quality, and a single metric is insufficient to evaluate all epigenomic assays and target types(8). Recent studies have further shown that the performance of CUT&Tag depends on experimental parameters, peak-calling strategy, duplicate handling, and target identity(37, 38).

However, existing studies have not fully resolved how experimental and analytical choices should be considered together when designing experiments for different transcription factors and histone modifications. In practice, the appropriate strategy may differ depending on whether the experiment aims to recover sharp transcription factor binding sites, quantify broad histone modification domains, compare CUT&Tag with ChIP-seq, or determine whether additional sequencing depth is still useful.

Recent CUT&Tag benchmarking studies have provided important guidance for experimental optimization, parameter selection, peak calling, and comparison with reference ChIP-seq datasets. These studies have clarified how CUT&Tag performs under defined benchmark settings and how specific protocol or analysis choices affect data quality. However, a distinct practical problem remains: when the target and biological question are given, investigators still need to decide which assay, sequencing depth, quality metric, peak-calling strategy, and signal representation best support that profiling goal.

Here, we analyzed CUT&Tag and ChIP-seq datasets across transcription factor binding and multiple histone modifications to evaluate how profiling strategies should be selected according to the target being profiled and the biological question being addressed. We used matched-depth analyses to examine how sequencing depth, peak-calling strategy, quality metrics, and signal representation affect genome-wide signal detection and assay concordance. Using CTCF as a sequence-specific transcription factor model, we further examined motif-supported detection, assay-specific peak groups, and the relationship between binary peak overlap and quantitative signal similarity. Together, these analyses provide data-driven guidance for chromatin profiling study design, in which assay choice, sequencing depth, quality control, peak calling, and downstream signal representation are considered according to the profiling goal rather than evaluated as isolated assay-performance metrics.

## Materials and Methods

### Data collection and sample metadata

Public CUT&Tag and ChIP-seq datasets were collected from the Gene Expression Omnibus (GEO)(39). We searched GEO for publicly available datasets deposited in 2020 or later that profiled selected histone modifications or CTCF using either CUT&Tag or ChIP-seq. In addition, we included previously curated public datasets from our group’s chromatin-profiling benchmarking collection. All included datasets were publicly available through GEO/SRA, and raw sequencing data were downloaded and processed uniformly from raw reads using the same computational workflow. Sample metadata, including GEO accession, assay type, target, cell type, treatment condition, sequencing layout, and antibody information when available, were manually curated from GEO records and associated publications.

### Read alignment, filtering, and fragment generation

Sequencing reads preprocessing was adapted from previous study(40). Raw paired-end (PE) and single-end (SE) reads were aligned to the human reference genome (GRCh38/hg38) using Bowtie2(41). Alignments with a mapping quality below 30 were removed using SAMtools(42). We retained properly paired primary alignments on chromosomes 1-22 and X. For PE libraries, read pairs with identical aligned 5′ coordinates at both ends were treated as duplicates, and one pair was retained. We converted the paired alignments to BEDPE using BEDTools(43) and represented each pair as a single fragment spanning the outermost aligned coordinates of the two mates. For SE libraries, reads with the same chromosome, aligned 5′ coordinate, and strand were treated as duplicates, and one read was retained. The retained single-end alignments were also converted to BED format. The resulting BED files were sorted by genomic coordinate and used for peak calling, sequencing-depth downsampling, FRiP calculation, and other peak-based analyses. We also generated fragment-level bedGraph tracks using BEDTools genomecov for signal visualization and downstream quantitative analyses.

### CTCF Peak Calling

Peak identification was performed using MACS2(34), SICER2(35), and SEACR(36) with parameter settings chosen to provide a consistent and unbiased basis for comparison across tools. MACS2 (v2.2.7) was run with -q 0.01 --nomodel for both paired-end and single-end libraries, using PE and SE mode respectively, and with --extsize 150 additionally specified for single-end data. The input files had already been deduplicated, so MACS2 was run with (--keep-dup all) to avoid additional duplicate filtering.

SICER2 (v2.1.1) peak calling was performed on BED-format files derived from each dataset. For paired-end libraries, we used fragment-level BED files generated from properly paired alignments, in which each read pair was collapsed into a single genomic interval representing the inferred fragment. For single-end libraries, aligned reads were converted to BED format and uniformly extended to 150 bp prior to SICER2 processing. All SICER2 analyses were performed using the narrow window and gap parameters (W50–G150) with an FDR of 0.01.

SEACR (v1.3) was run on bedGraph coverage tracks normalized per million retained reads or fragments. We used the arguments 0.01 non stringent without a control track to select the top 1% of candidate regions ranked by total coverage signal.

### Sequencing depth downsampling analysis

To evaluate the effect of sequencing depth on assay performance, we performed a systematic downsampling analysis for each dataset. For each sample, mapped reads were first converted to BED format after applying the same preprocessing and filtering criteria used for the full-depth data. Paired-end datasets were represented at the fragment level, whereas single-end datasets were extended to a fixed fragment size (150bp) before downstream analysis.

For each sample, reads/fragments were randomly shuffled and subsampled to a series of sequencing depths at 1-million-read intervals. At each depth, ten independent downsampling replicates were generated to account for stochastic variation introduced by random sampling. Each downsampled dataset was then processed using the same peak-calling workflow as the corresponding full-depth dataset, with identical parameters for each peak caller.

For each downsampled dataset, we calculated FRiP, the number of called peaks, and the total genomic coverage of peak regions. For CTCF datasets, we further quantified the number of motif-containing peaks and the fraction of peaks supported by CTCF motif overlap. The resulting metrics were used to evaluate how sequencing depth affected enrichment, peak discovery, and motif-supported binding-site recovery for CUT&Tag and ChIP-seq datasets.

### FRiP score and peak-level metrics

For each dataset, FRiP was calculated as the fraction of mapped and filtered reads or fragments overlapping called peak regions. Peak files were first sorted and merged using BEDTools(43) to generate a nonredundant set of peak intervals. The number of reads/fragments overlapping the merged peak regions was then counted using BEDTools intersect, and the total number of mapped and filtered reads/fragments was obtained from the corresponding BAM file. FRiP was computed as the ratio of peak-overlapping reads/fragments to total mapped and filtered reads/fragments.

We also calculated peak-level metrics for each dataset, including the total number of called peaks and the total genomic length covered by peak regions. Peak number was used to measure the extent of peak recovery, while total peak-covered length reflected the cumulative genomic span of detected enrichment. For CTCF datasets, we additionally quantified motif-supported peaks by intersecting called peaks with CTCF motif annotations (hg38). The number of motif-overlapping peaks and the fraction of peaks with motif support were used to evaluate the recovery of canonical CTCF binding sites. These metrics were calculated for both full-depth and downsampled datasets and were used to compare assay performance across sequencing depths, peak callers, and experimental technologies.

### Union peak construction and occupancy analysis

To systematically compare CTCF peak detection across K562 datasets, assays, and peak callers, we constructed a unified set of candidate CTCF-enriched regions. Peak files generated from all CTCF datasets and peak callers were first combined and sorted. Overlapping or adjacent peak regions were merged using BEDTools to generate broad candidate regions. To reduce the effect of variable peak widths across peak callers and assays, each merged candidate region was further divided into non-overlapping 300-bp bins. The resulting 300-bp bins were defined as union peaks and used as standardized genomic units for downstream overlap and occupancy analyses.

For each union peak, we determined whether it overlapped a peak called in each individual dataset. A binary peak-overlap matrix was then generated, where each row represented a union peak and each column represented a peak set from one sample and peak caller. An occupancy score was calculated for each union peak as the number of peak sets in which the union peak was detected. We also calculated assay-specific occupancy scores by counting peak overlaps separately within ChIP-seq and CUT&Tag datasets. Higher occupancy scores indicate regions that were reproducibly detected across more datasets, whereas low-occupancy union peaks represent regions detected in only a limited number of samples or conditions.

To evaluate the relationship between occupancy and canonical CTCF binding, union peaks were intersected with CTCF motif annotations based on the hg38 genome assembly. Union peaks overlapping CTCF motifs were considered motif-supported peaks. We then compared occupancy score distributions between motif-supported and non-motif-supported union peaks.

To identify representative assay-shared and assay-specific confident CTCF regions, union peaks were grouped according to their ChIP-seq-specific and CUT&Tag-specific occupancy scores. Occupancy score thresholds were selected based on the visual separation of high-occupancy regions in the ChIP-seq and CUT&Tag occupancy heatmap. Shared confident CTCF peaks were defined as union peaks with ChIP-seq occupancy score >22 and CUT&Tag occupancy score >2. ChIP-seq-specific confident CTCF peaks were defined as union peaks with ChIP-seq occupancy score >20 and CUT&Tag occupancy score = 0. CUT&Tag-specific confident CTCF peaks were defined as union peaks with ChIP-seq occupancy score = 0 and CUT&Tag occupancy score >1. These thresholds were used to define high-confidence representative groups rather than exhaustive categories of all assay-biased regions.

For additional comparison, low-occupancy assay-restricted groups were also defined. ChIP-seq-restricted low-occupancy peaks were defined as union peaks with ChIP-seq occupancy score = 1 and CUT&Tag occupancy score = 0, whereas CUT&Tag-restricted low-occupancy peaks were defined as union peaks with ChIP-seq occupancy score = 0 and CUT&Tag occupancy score = 1. Each group was further divided into motif-supported and non-motif-supported subsets by intersecting union peaks with CTCF motif annotations.

### Signal quantification across union peaks

To compare CTCF signal intensity across diverse cell types and assays, the 300-bp union peaks were used as a fixed feature set for read counting. The union peak BED file was first converted to SAF format by assigning each 300-bp interval a unique peak ID and converting genomic coordinates to the 1-based coordinate system required by featureCounts(44). Mapped and filtered BAM files containing high-quality alignments on canonical chromosomes were used as input for signal quantification.

BAM files were separated into paired-end and single-end datasets based on paired-end alignment flags. For paired-end datasets, featureCounts was run in paired-end mode to count fragments overlapping each union peak. For single-end datasets, featureCounts was run in single-end mode to count reads overlapping each union peak. This procedure generated peak-by-sample count matrices in which each row represented a 300-bp union peak and each column represented one CTCF dataset.

The resulting count matrices provided a continuous measurement of CTCF enrichment across the common union peak set. These matrices were used for downstream analyses such as PCA, clustering, and heatmap visualization to evaluate whether CTCF signal profiles were primarily associated with cell type, assay type, or other experimental factors. This analysis complemented the binary occupancy analysis by quantifying signal intensity across union peaks rather than only whether a peak was called in each dataset.

### Statistical analysis of pairwise similarity

To evaluate CTCF peak-distribution similarity across datasets, peaks identified by MACS2, SICER2, and SEACR were merged and divided into non-overlapping 300-bp genomic intervals. A binary peak-by-sample matrix was generated by recording whether each interval overlapped a called peak in each sample. Pairwise similarity between samples was quantified using the Jaccard index, and only upper-triangular sample pairs were retained to avoid duplicate comparisons. Jaccard values were constrained to the interval [10⁻⁶, 1 − 10⁻⁶] and transformed using the logit function.

For each sample pair, we recorded whether the samples shared the same cell type, experimental technology, peak caller, and treatment group. Treatment was classified as WT or Other for this analysis. A multivariable linear model was fitted as:
logit(similarity) ~ same_cell + same_tech + same_caller + same_treatment_group

To evaluate quantitative CTCF signal similarity, logCPM-normalized signal values across the merged CTCF peak set were used. The 50,000 peaks with the highest variance across samples were selected, and pairwise Pearson correlation coefficients were calculated between samples using signal intensities across these peaks. Correlation coefficients were constrained to the interval [−1 + 10⁻⁶, 1 − 10⁻⁶] and transformed using the Fisher z transformation. For each sample pair, matching status for cell type, experimental technology, and treatment was recorded, and a multivariable linear model was fitted as:
z ~ same_cell + same_tech + same_treatment

Because individual samples contributed to multiple pairwise comparisons, pairwise observations were not statistically independent. For both peak-overlap and signal-intensity analyses, uncertainty was estimated using a leave-one-sample-out jackknife procedure. The corresponding model was repeatedly refitted after excluding all pairwise comparisons involving one sample at a time. Jackknife standard errors were calculated from the resulting coefficient distributions. Two-sided P values and 95% confidence intervals were calculated using a t distribution with n - 1 degrees of freedom, where n is the number of unique samples included in the analysis. Positive coefficients indicate greater similarity between samples sharing the corresponding attribute after adjustment for the other variables.

### Genomic annotation and functional analysis

The percentage of peaks annotated to promoter regions was calculated as the fraction of peaks overlapping hg38 promoter regions. Promoter regions were defined as 4-kb windows centered on transcription start sites, corresponding to ±2 kb from each TSS. Peaks overlapping enhancer, intronic, and intergenic regions were annotated using the same overlap-based approach. The peak annotation was done using GREAT(45).

## Software and code availability

All analyses were performed using publicly available bioinformatics tools and custom scripts. The custom scripts used for data processing, peak calling, downsampling, and downstream analyses are available at https://github.com/tmx1228/CUTTag-guidelines.

## Results

### An analytical framework for target-aware chromatin profiling design

Direct comparison of public CUT&Tag and ChIP-seq datasets can be affected by differences in original sequencing depth, read layout, target protein, and computational processing. We therefore first established a matched-depth analytical framework to evaluate profiling strategies under standardized analysis settings (Fig. 1). ChIP-seq and CUT&Tag differ in several key experimental steps. ChIP-seq relies on chromatin crosslinking, fragmentation, immunoprecipitation, crosslink reversal, library preparation, and sequencing(8, 9) , whereas CUT&Tag profiles antibody-targeted chromatin in situ through pA-Tn5-mediated tagmentation(10–12) (Fig. 1a). Public CUT&Tag and ChIP-seq datasets can inform chromatin profiling study design, but their use is affected by differences in original sequencing depth, read layout, target, and computational processing. We therefore established an analytical framework that combines matched-depth downsampling, standardized peak calling, and multi-metric evaluation (Fig. 1b).

**Figure 1.**
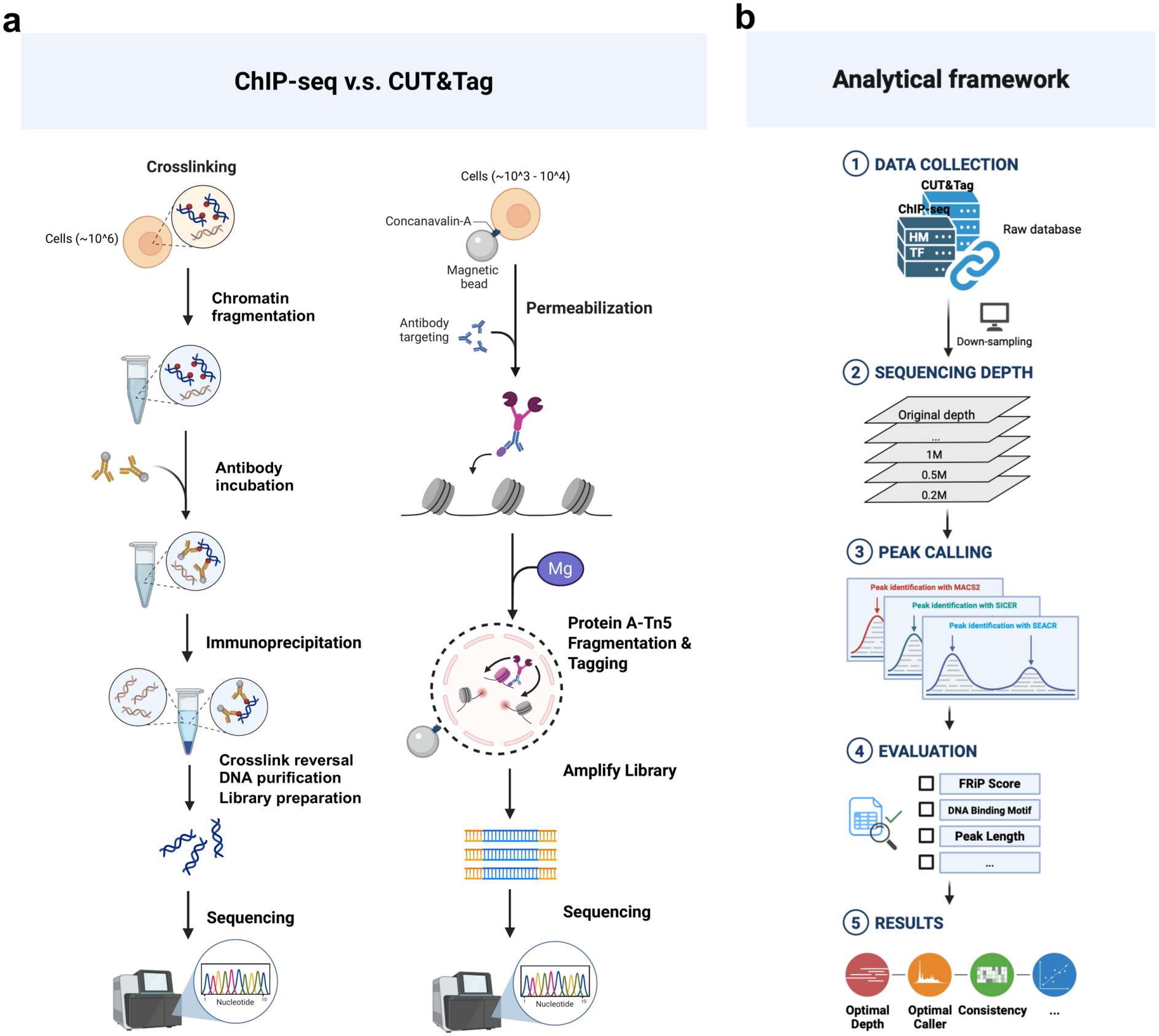
Experimental overview and analysis workflow for comparison of ChIP-seq and CUT&Tag. (a) Schematic plots of the ChIP-seq and CUT&Tag workflows. ChIP-seq involves chromatin crosslinking, chromatin fragmentation, antibody incubation, immunoprecipitation, crosslink reversal, DNA purification, library preparation, and sequencing. CUT&Tag involves cell immobilization on concanavalin A-coated beads, permeabilization, antibody targeting, protein A-Tn5 mediated fragmentation and tagging, library amplification, and sequencing. (b) Schematic of the analytical pipeline used for analytical workflow of ChIP-seq and CUT&Tag datasets. Raw data were collected from public repositories, down-sampled to multiple sequencing depths, processed with MACS2, SICER2, and SEACR for peak calling, and evaluated using FRiP score, motif enrichment, peak length, and related metrics to compare assay performance and consistency.

We first collected a large set of publicly available CUT&Tag and ChIP-seq datasets across multiple cell types and chromatin targets, including CTCF and histone modifications representing both narrow and broad genomic features. These datasets were selected to cover diverse biological contexts and sequencing depths, allowing us to evaluate how assay and analysis choices vary according to the target being profiled and the chromatin feature type.

Raw reads from each dataset were downsampled to predefined read depths before downstream analysis, allowing datasets generated at different original depths to be compared at equivalent read depths. Each downsampled dataset was then processed with commonly used peak callers, including MACS2(34), SICER2(35), and SEACR(36). We evaluated the resulting profiles using multiple metrics, including FRiP score, peak number, total peak-covered genome length, peak length, and agreement between CUT&Tag and ChIP-seq. For CTCF, we further evaluated motif-related peak properties by quantifying peaks containing the canonical CTCF motif (Fig. 1b).

Because the collected public datasets included both paired-end (PE) and single-end (SE) libraries, we next asked whether both read layouts could be used within the same analytical framework. Read layout may affect peak calling, especially for transcription factor profiles where fragment information can influence peak boundaries and motif-centered localization. To evaluate this effect while controlling for sample and experimental differences, we generated pseudo single-end data from paired-end CTCF ChIP-seq datasets by randomly retaining one read from each read pair (Fig. S1a). Peak numbers and genomic annotation patterns were broadly comparable between paired-end and pseudo single-end data (Fig. S1b, c, e). At the same time, paired-end data detected slightly more motif-containing peaks, produced longer peaks, and showed better motif-centered localization (Fig. S1d, f, g). These analyses supported the inclusion of both paired-end and single-end datasets in the study-design framework, while showing that read layout should be considered when interpreting motif-related peak properties and peak length.

### Sequencing-depth requirements differ among histone modifications in CUT&Tag and ChIP-seq

Different histone modifications vary substantially in their genomic distribution, signal breadth, and enrichment strength, which may influence the sequencing depth required for reliable detection. The original CUT&Tag study suggested that ChIP-seq may require greater sequencing depth to distinguish chromatin features from background(11). However, this observation was based on selected chromatin features and does not define whether sequencing-depth requirements are shared across histone modifications with different genomic distributions. We therefore asked how different histone modification profiles respond to increasing sequencing depth under matched analysis conditions.

We analyzed K562 CUT&Tag and ChIP-seq datasets for six histone modifications, including H3K27ac, H3K27me3, H3K36me3, H3K4me1, H3K4me3, and H3K9me3 (Fig. 2). Mapped reads were downsampled to a series of predefined depths, and 10 independent downsampling replicates were generated at each depth. These downsampled datasets were processed using the same pipeline as the full datasets. FRiP score, SICER2-defined peak number, and total peak-covered genome length were then quantified to evaluate how each histone mark changed with sequencing depth.

**Figure 2.**
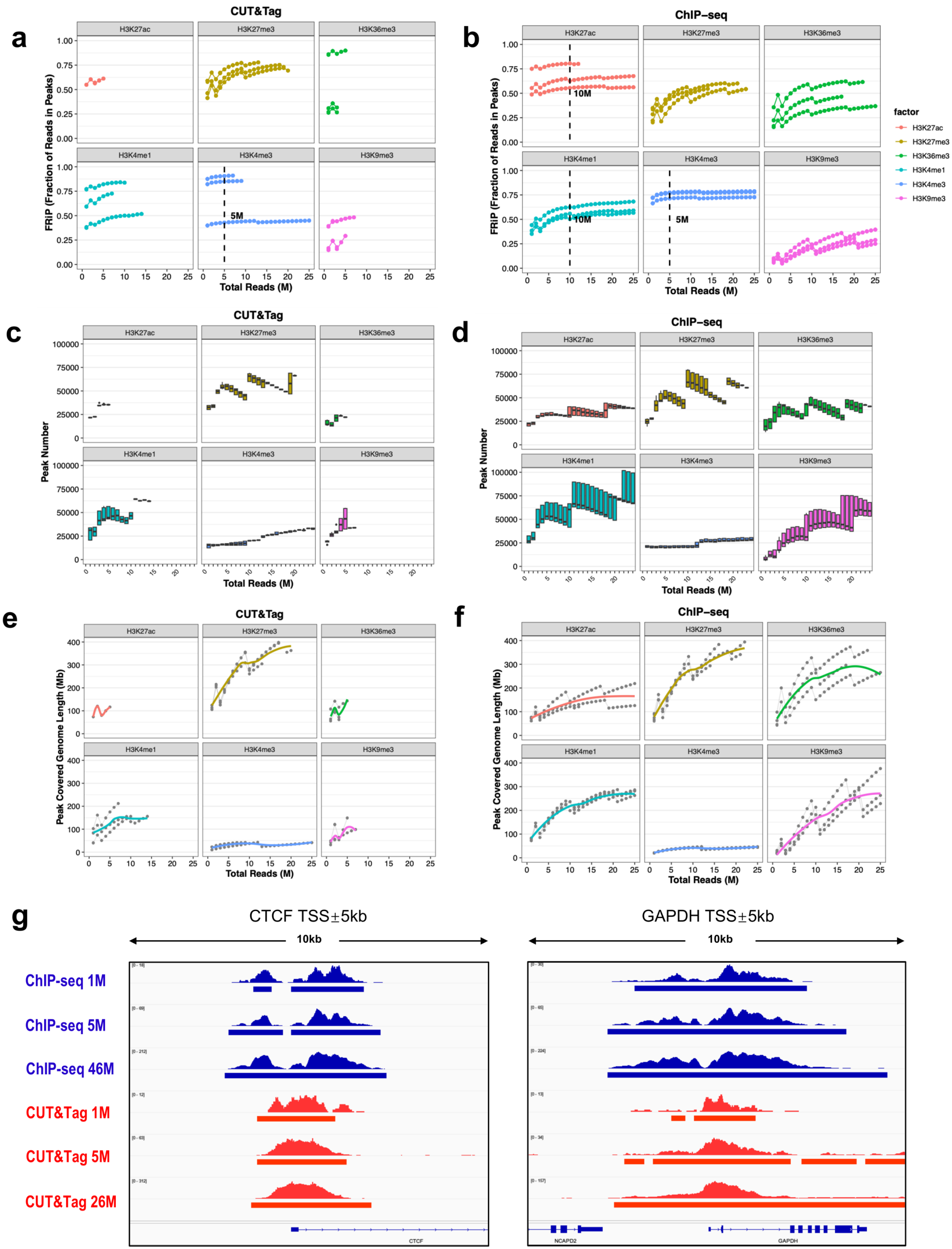
Sequencing depth responses of histone modification profiles in CUT&Tag and ChIP-seq. (a, b) FRiP scores across sequencing depths for histone modification datasets in K562 cells after random down sampling to matched read depths. CUT&Tag data are shown in (a) and ChIP-seq data are shown in (b). Histone modifications include H3K27ac, H3K27me3, H3K36me3, H3K4me1, H3K4me3, and H3K9me3. Black dashed lines indicate sequencing depths highlighted for comparison. (c, d) Peak number distributions across sequencing depths for CUT&Tag (c) and ChIP-seq (d) datasets. (e, f) Total peak-covered genome length across sequencing depths for CUT&Tag (e) and ChIP-seq (f) datasets. Each dot represents a down sample, and the line is trend of all samples. (g) Representative genome browser views of H3K4me3 CUT&Tag and ChIP-seq signal at the CTCF and GAPDH gene loci. Signal tracks and SICER2 peaks are shown for 1M reads, 5M reads, and higher-depth datasets (26M CUT&Tag and 46M ChIP-seq). CUT&Tag tracks are shown in red and ChIP-seq tracks in blue.

FRiP analysis showed that different histone marks showed distinct responses to increasing sequencing depth in both assays (Fig. 2a, b). In CUT&Tag, H3K4me3 increased rapidly at low sequencing depth, and additional reads provided only limited improvement after approximately 5 million reads. H3K27me3, H3K36me3, H3K4me1, and H3K9me3 increased more gradually across the tested depth range (Fig. 2a). In ChIP-seq, H3K4me3, H3K27ac, and H3K4me1 showed relatively early stabilization, with limited additional increase beyond approximately 5-10 million reads for H3K4me3 and approximately 10 million reads for H3K27ac and H3K4me1. H3K27me3, H3K36me3, and H3K9me3 also increased more gradually with sequencing depth (Fig. 2b). Together, these patterns suggest that, in both assays, broader histone marks generally require deeper sequencing to recover signal more completely.

Peak-based metrics showed a similar overall pattern in both assays (Fig. 2c–f). For H3K4me3, SICER2-defined peak number and total peak-covered genome length increased rapidly at low sequencing depth, and additional reads produced only limited further increases in both CUT&Tag and ChIP-seq. Broad marks, including H3K27me3, H3K36me3, H3K4me1, and H3K9me3, continued to gain SICER2-defined peaks and expand in genomic coverage as sequencing depth increased, although the degree of increase differed across marks and between assays. This trend was especially evident for H3K4me1 and H3K9me3, for which neither peak number nor peak-covered genome length stabilized within the tested depth range.

To visualize how downsampling affected local signal tracks, we examined representative H3K4me3 profiles at two promoter-associated loci. At the CTCF and GAPDH gene loci, the major H3K4me3 enrichment patterns were already visible at moderate sequencing depth in both CUT&Tag and ChIP-seq (Fig. 2g). Higher-depth data mainly increased signal strength and made the enriched regions more continuous, rather than substantially changing the main signal patterns.

Together, these results show that sequencing-depth requirements are not determined by assay type alone, but also depend strongly on the histone modification being profiled. Promoter-associated H3K4me3 required relatively modest sequencing depth, whereas broader histone modifications required deeper sequencing for more complete detection. These findings argue against applying a single universal depth threshold to all histone modification CUT&Tag or ChIP-seq experiments, and support a mark-aware strategy for chromatin profiling study design.

### Sequencing depth affects CTCF signal and peak detection

We next turned to transcription factor profiling using CTCF as a representative sequence-specific factor, because it has relatively localized binding sites and sufficient publicly available CUT&Tag and ChIP-seq datasets. CTCF peaks are relatively narrow, so peak-based analyses can be sensitive to how enriched regions are defined. We therefore first examined how peak-calling strategy affected basic properties of CTCF peak calls before evaluating sequencing-depth effects. For this analysis, we processed 122 public CTCF datasets generated by CUT&Tag or ChIP-seq using three commonly used peak callers, MACS2(34), SEACR(36), and SICER2(35). We observed clear caller-dependent differences in detected CTCF peaks, and these differences were evident in multiple readouts. Specifically, FRiP values varied across peak callers in both CUT&Tag and ChIP-seq datasets, with SICER2 producing the highest FRiP values among the three tested callers under this workflow (Fig. S2a). Peak length distributions also differed across MACS2, SEACR, and SICER2 in both paired-end and single-end CTCF datasets (Fig. S2b). Peak counts showed similar caller-dependent differences across cell types (Fig. S2c). Based on these FRiP results, we used SICER2 for the K562 CTCF sequencing-depth analysis. This also allowed us to use the same peak caller as in the histone modification analyses.

To assess how sequencing depth affects CTCF peak detection, we downsampled K562 CUT&Tag and ChIP-seq datasets to predefined depths and examined FRiP, total peak count, and the number of peaks containing the canonical CTCF motif (Fig. 3a-j).

**Figure 3.**
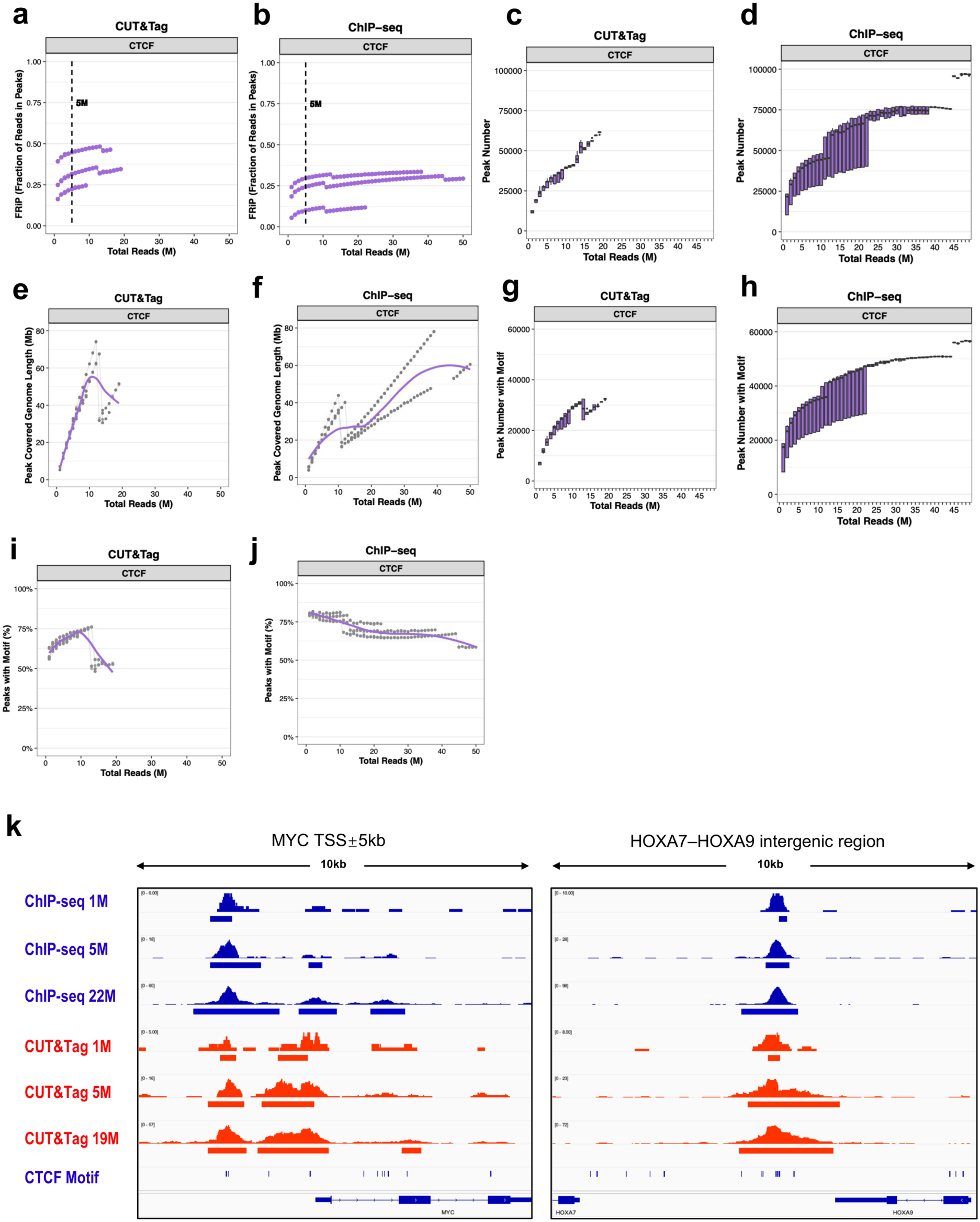
Sequencing depth comparison of CUT&Tag and ChIP-seq for transcription factor. (a, b) FRiP scores across sequencing depths for CTCF datasets in K562 cells after random down sampling to matched read depths. CUT&Tag data are shown in (a) and ChIP-seq data are shown in (b). Black dashed lines indicate sequencing depths highlighted for comparison. (c, d) Peak number distributions across sequencing depths for CUT&Tag (c) and ChIP-seq (d) datasets. (e, f) Total peak-covered genome length across sequencing depths for CUT&Tag (e) and ChIP-seq (f) datasets. Each dot represents a down sample, and the line is trend of all samples. (g, h) Number of peaks with motif distribution across sequencing depths for CUT&Tag (g) and ChIP-seq (h) datasets. (i, j) Percentage of peaks with motif distribution across sequencing depths for CUT&Tag (i) and ChIP-seq (j) datasets. (k) Representative IGV views of CTCF signal tracks and SICER2 peaks at matched sequencing depths in CUT&Tag and ChIP-seq. Tracks are shown for 1M and 5M reads for both assays, together with higher-depth datasets (19M CUT&Tag and 22M ChIP-seq). CUT&Tag tracks are shown in red and ChIP-seq tracks in blue.

FRiP increased rapidly at low sequencing depth in both CUT&Tag and ChIP-seq, with limited further improvement after approximately 5 million reads (Fig. 3a, b). In contrast, the peak number and motif-containing peak number continued to increase with additional sequencing depth (Fig. 3c, d, g, h). Peak-covered genome length also increased at low and intermediate depths but became less stable at higher depths, especially in CUT&Tag (Fig. 3e, f). Thus, if sequencing depth is evaluated only by FRiP, approximately 5 million reads would appear sufficient. However, additional sequencing still recovered more CTCF peaks, including motif-supported peaks.

The motif-positive fraction provided a further distinction between peak recovery and peak interpretability. In CUT&Tag, the percentage of peaks containing a CTCF motif increased at low and intermediate depths but decreased at the highest depths examined (Fig. 3i). In ChIP-seq, the motif-positive fraction gradually decreased as sequencing depth increased (Fig. 3j). Therefore, deeper sequencing recovered more motif-supported CTCF peaks in absolute number, but also increased motif-free peak calls. Representative browser views at the MYC promoter and the HOXA7-HOXA9 intergenic region illustrated this point at individual loci (Fig. 3k). At these loci, the major CTCF signals were visible at moderate depth, while higher-depth data increased local signal intensity and changed some peak calls. (Fig. 3k).

Because peak-based metrics also depend on how enriched regions are represented, we compared peak length distributions between CUT&Tag and ChIP-seq at matched sequencing depth (Fig. S3). Several histone marks showed broadly similar peak length ranges between the two assays, whereas others showed assay-dependent shifts in peak length distribution. This difference was most evident for CTCF, where ChIP-seq peaks were concentrated in a narrower length range and CUT&Tag peaks showed a broader distribution with a longer right tail. These results indicate that matched sequencing depth does not necessarily produce matched peak structures, especially for narrow transcription factor profiles.

Together, these analyses provide a practical way to evaluate sequencing depth for CTCF-like transcription factors. In K562 CTCF datasets, approximately 5 million reads were sufficient to recover the major enrichment signal measured by FRiP and visible in browser tracks. Increasing depth beyond 5 million reads continued to recover additional peaks and motif-containing peaks, suggesting that 10-15 million reads may be useful when the goal is more comprehensive motif-supported peak discovery. At higher depths, however, newly detected peaks should be interpreted with caution because the motif-positive fraction decreased and peak-level representations became less stable. Thus, sequencing depth for CTCF profiling should be chosen according to the intended readout, rather than judged by FRiP alone.

### CUT&Tag and ChIP-seq share peak coverage but retain assay-specific regions with increasing depth

We next asked whether increasing sequencing depth makes CUT&Tag and ChIP-seq converge to the same peak-covered regions. For each matched-depth comparison, peak-covered genomic regions were partitioned into shared coverage, CUT&Tag-only coverage, and ChIP-seq-only coverage (Fig. 4a). This analysis allowed us to compare how much peak-covered genome was shared between the two assays and how much remained assay-specific across sequencing depths.

**Figure 4.**
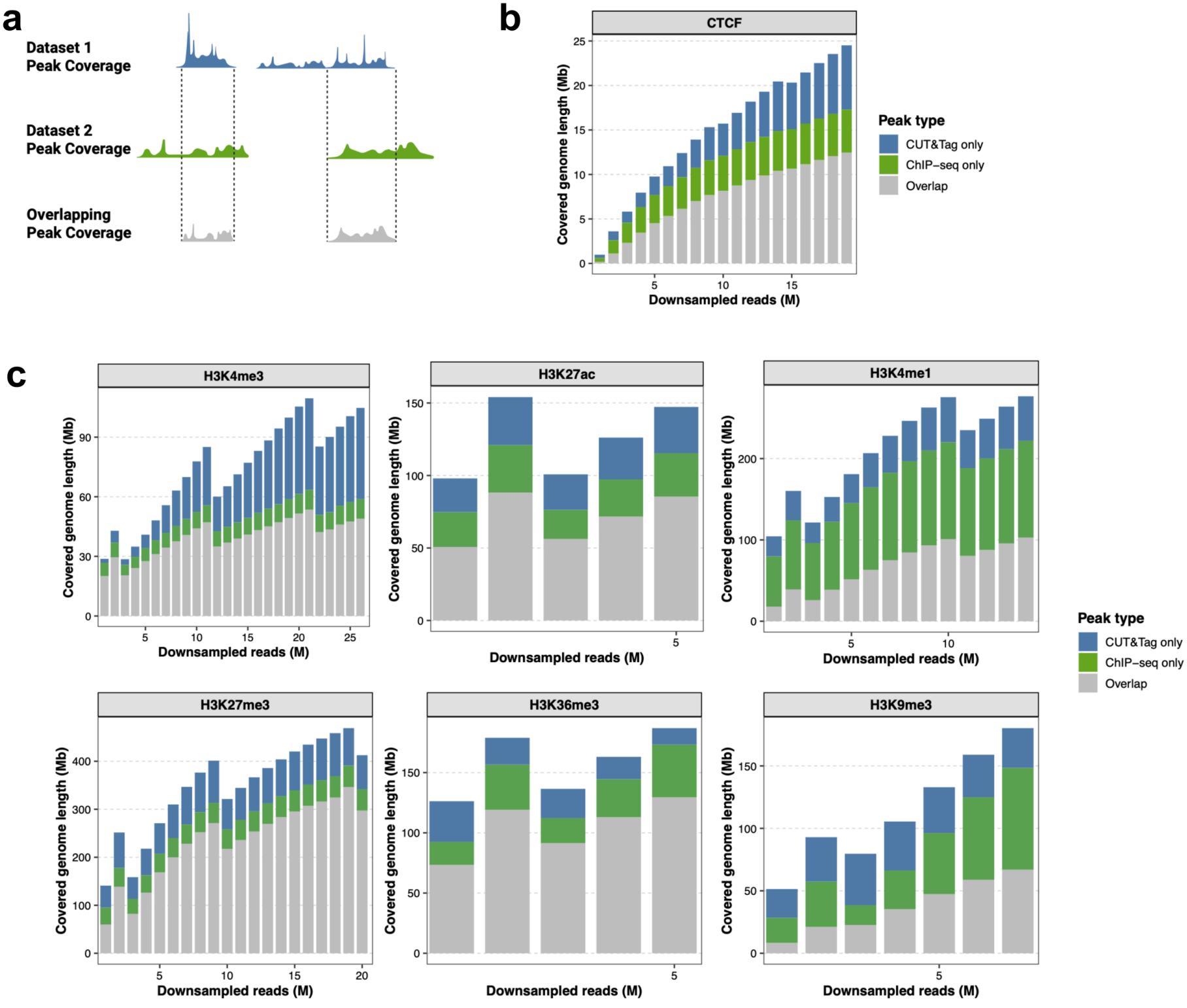
CUT&Tag and ChIP-seq identify shared and technique-specific peak coverage across sequencing depths. (a) Schematic illustration of peak coverage comparison between two datasets. Overlapping peak coverage was defined as the genomic region shared by both datasets, whereas non-overlapping regions were assigned as dataset-specific peak coverage. (b) Total peak-covered genome length for CTCF peaks partitioned into overlapping, CUT&Tag-specific, and ChIP-seq–specific across different sequencing depths. (c) Total peak-covered genome length for histone modifications partitioned into overlapping, CUT&Tag-specific, and ChIP-seq–specific across different sequencing depths. Histone modifications shown are H3K4me3, H3K27ac, H3K4me1, H3K27me3, H3K36me3, and H3K9me3. For each sequencing depth, total peak-covered genome length was decomposed into shared and assay-specific fractions to compare how peak overlap changes with increasing read depth. CTCF peaks were identified using MACS2 narrow peak calling, and histone modification peaks were identified using SICER2.

For CTCF, total peak-covered genome length increased with sequencing depth, and the shared component also expanded as more reads were included (Fig. 4b). However, both CUT&Tag-only and ChIP-seq-only peak coverage remained detectable across the examined depths. A similar pattern was observed for histone modifications, although the amount of shared and assay-specific coverage differed across marks (Fig. 4c). For example, H3K4me3 and H3K27me3 showed clear increases in shared coverage with depth, whereas H3K4me1 retained a substantial ChIP-seq-only component.

These results show that CUT&Tag and ChIP-seq share a substantial fraction of peak-covered regions, and deeper sequencing can increase this shared component. However, increasing depth does not make the two assays converge to identical peak-covered regions. This suggests that assay-specific peak coverage cannot be explained only by insufficient sequencing depth, motivating a more detailed analysis of assay-specific peak groups.

### Peak recurrence distinguishes shared and assay-biased CTCF peak groups

Because increasing sequencing depth did not eliminate CUT&Tag-only or ChIP-seq-only CTCF peak coverage, we next asked whether these regions represented low-recurrence peak calls or reproducible assay-specific peak groups. We constructed a merged CTCF union peak set from K562 CUT&Tag and ChIP-seq datasets and counted the number of datasets in which each region was detected as a peak (Methods). We refer to this dataset-level recurrence as the occupancy score (Fig. 5a). We also annotated whether each union peak contained a CTCF motif, because motif presence provides an additional way to evaluate CTCF peak support. This framework allowed us to compare shared and assay-associated CTCF peak groups using both dataset-level recurrence and motif support. We found that motif-containing peaks generally showed higher ChIP-seq occupancy scores than motif-free peaks across CUT&Tag occupancy groups, indicating that motif-supported CTCF peaks were more recurrent across datasets (Fig. 5b). We then used joint CUT&Tag and ChIP-seq occupancy scores to classify motif-containing peaks into operational groups, including shared confident (recurrent) peaks, ChIP-seq-associated confident peaks, and CUT&Tag-associated confident peaks (Fig. 5c, Methods). These labels describe recurrence patterns across the collected datasets.

**Figure 5.**
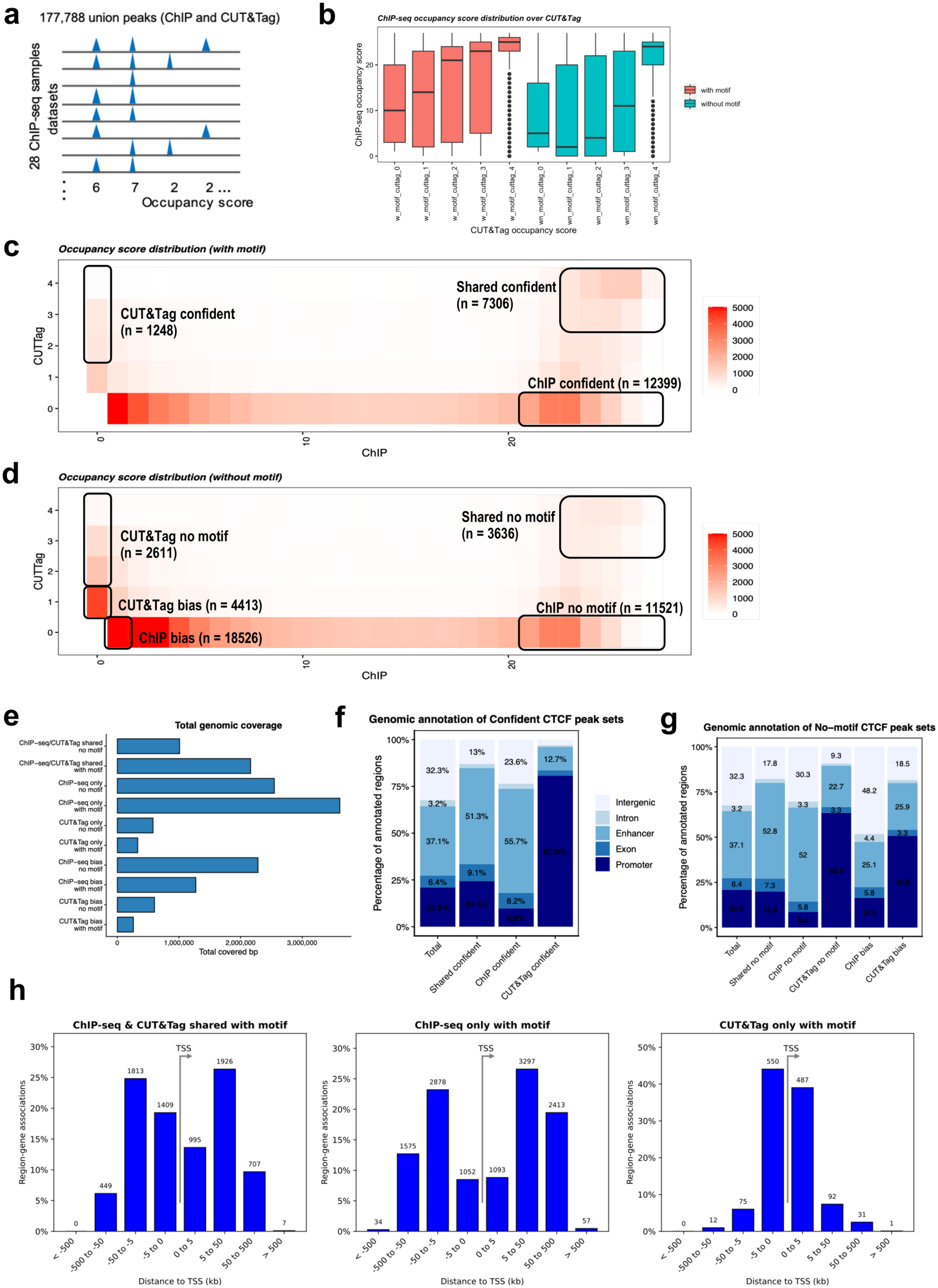
K562 CTCF Consistency between CUT&Tag and ChIP-seq. (a) Schematic illustration of occupancy score calculation across merged CTCF union peaks from K562 CUT&Tag and ChIP-seq datasets. For each union peak, the number of datasets in which the region was detected as a peak was counted as its occupancy score. (b) Distribution of ChIP-seq occupancy scores for union peaks stratified by CUT&Tag occupancy score groups and by the presence or absence of a CTCF motif. Motif-containing peaks generally show higher ChIP-seq occupancy across CUT&Tag occupancy groups. (c, d) Heatmaps showing the joint distribution of CUT&Tag and ChIP-seq occupancy scores for motif-containing peaks (c) and motif-free peaks (d). Color intensity indicates the number of union peaks (total=177,788) in each occupancy-score combination. Boxed regions indicate peak groups used for downstream classification, including shared confident, ChIP-seq confident, CUT&Tag confident, and assay-biased peak groups. (e) Total genomic coverage length of classified CTCF peak groups, including shared peaks, assay-specific peaks, motif-containing peaks, motif-free peaks, and bias-associated peak groups. (f) Genomic annotation of confident CTCF peak sets, including all union peaks, shared confident peaks, ChIP-seq confident peaks, and CUT&Tag confident peaks. Bars show the percentage of annotated regions assigned to promoters, exons, enhancers, introns, or intergenic regions. (g) Genomic annotation of motif-free CTCF peak sets, including all union peaks, shared no-motif peaks, ChIP-seq no-motif peaks, CUT&Tag no-motif peaks, ChIP-seq bias peaks, and CUT&Tag bias peaks. Bars show the percentage of annotated regions assigned to each genomic category. (h) Distribution of motif-containing CTCF peak regions relative to transcription start sites (TSSs) for shared CUT&Tag/ChIP-seq peaks, ChIP-seq-only peaks, and CUT&Tag-only peaks. Bars show the percentage of region-gene associations within each distance bin, and numbers above bars indicate the number of associated regions in each bin. CUT&Tag-only motif-containing peaks are more concentrated near TSS-proximal regions compared with shared and ChIP-seq-only motif-containing peaks.

We applied the same occupancy-based classification to motif-free peaks. These peaks showed stronger assay-associated patterns and were further classified into shared no-motif, ChIP-seq no-motif, CUT&Tag no-motif, ChIP-seq-biased, and CUT&Tag-biased groups (Fig. 5d). The ChIP-seq-biased group covered a larger genomic span than the corresponding CUT&Tag-biased group (Fig. 5e). These results indicate that motif-free CTCF peak groups showed stronger assay-associated structure than motif-containing peaks.

Genomic annotation analysis showed that the classified peak groups differed in genomic localization (Fig. 5f, g). CUT&Tag-confident peaks were strongly enriched at promoters, whereas shared-confident and ChIP-confident peaks were more broadly distributed across non-promoter annotations (Fig. 5f). Among motif-free groups, CUT&Tag-no-motif peaks were also more promoter-enriched, while ChIP-biased and ChIP-no-motif groups contained larger intronic and intergenic fractions (Fig. 5g). These annotation patterns suggest that assay-associated CTCF peak groups differ not only in recurrence and motif status, but also in genomic localization. TSS-distance analysis showed the same trend: CUT&Tag-only motif-containing peaks were more concentrated near TSS-proximal regions than shared or ChIP-seq-only motif-containing peaks (Fig. 5h). Motif-free CUT&Tag-only and CUT&Tag-biased groups also showed stronger TSS-proximal enrichment than the corresponding ChIP-seq-associated groups (Fig. S4a-f).

We next asked whether these recurrence-based groups also differed in other descriptive features. The classified groups showed differences in associated gene ontology terms, peak number, and median peak length (Fig. S4g-i). Together, the occupancy-based analysis shows that assay-specific CTCF peaks are not a single homogeneous class. Instead, they include recurrent motif-supported groups as well as motif-free and assay-biased groups with different genomic localization patterns and peak properties.

### Data representation determines whether CTCF similarity reflects cell type or assay

After examining CTCF peak detection in K562 cells, we next asked how CUT&Tag and ChIP-seq CTCF profiles compare across cell types when the data are summarized as either binary peak overlap or quantitative signal intensity. We first evaluated CTCF similarity using binary peak overlap across merged union peak regions. In this representation, samples were primarily organized by cell type, with related cell types tending to cluster together across CUT&Tag and ChIP-seq datasets (Fig. 6a, b; Fig. S5a). To quantify this pattern, we modeled pairwise peak-overlap similarity as a function of cell type, assay technology, treatment group, and other technical variables. Cell type showed the largest effect, whereas assay technology showed smaller effects (Fig. 6c). These results indicate that binary peak overlap mainly captures cell-type-associated CTCF peak distribution.

**Figure 6.**
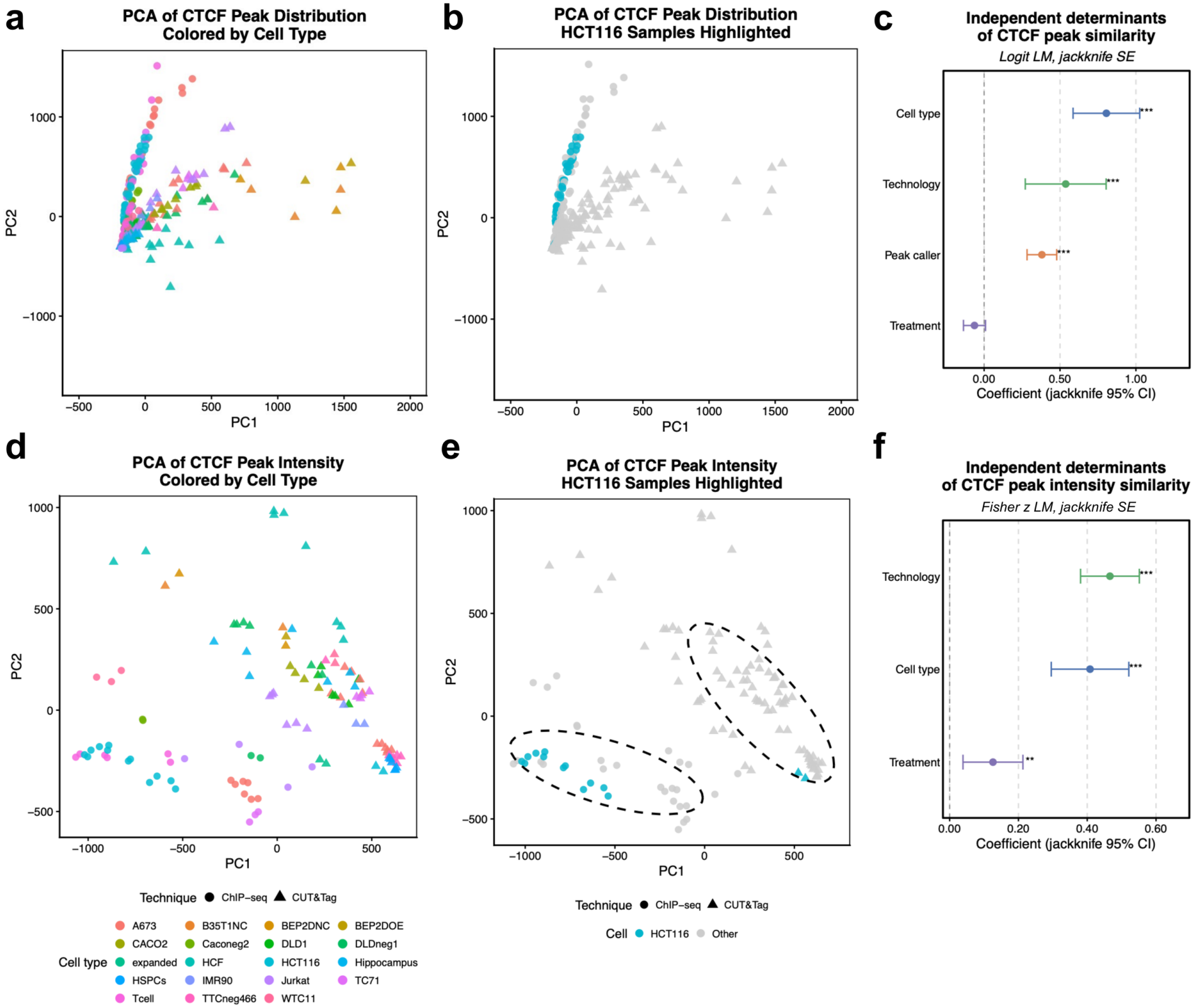
Comparison of CTCF peak characteristics and determinants of peak similarity across CUT&Tag and ChIP-seq datasets. (a) Principal component analysis (PCA) of CTCF peak distribution based on binary peak overlap status across samples, with samples colored by cell type and shaped by experimental technique. (b) Same as (a), highlighting HCT116 samples in cyan and all other cell types in gray. (c) Estimated independent effects of cell type, technology, peak caller, and treatment on CTCF peak distribution similarity using a linear model based on logit-transformed Jaccard similarity. Coefficients are shown with 95% confidence intervals estimated by jackknife standard errors. (d) Principal component analysis (PCA) of CTCF peak intensity based on reads enrichment across merged peak regions, with samples colored by cell type and shaped by experimental technique.(e) Same as (d), highlighting HCT116 samples in cyan and all other cell types in gray. (f) Estimated independent effects of technology, cell type, and treatment on CTCF peak intensity similarity. Coefficients are shown with 95% confidence intervals estimated by jackknife standard errors.

We then asked whether the same structure was observed when CTCF profiles were represented by quantitative signal intensity rather than binary peak overlap. In this representation, PCA showed a stronger separation between CUT&Tag and ChIP-seq datasets (Fig. 6d). Highlighting HCT116 samples further showed that datasets from the same cell type remained related, but CUT&Tag and ChIP-seq occupied partially distinct regions of the PCA space (Fig. 6e). Hierarchical clustering of pairwise signal-intensity similarity showed the same assay-associated structure (Fig. S5b). When we modeled pairwise signal-intensity similarity, assay technology showed the largest effect, followed by cell type and treatment group (Fig. 6f). These results indicate that quantitative CTCF signal profiles are more sensitive to assay technology than binary peak-overlap profiles.

Together, these analyses show that cross-assay CTCF similarity is representation-dependent. Binary peak overlap mainly captures cell-type-associated peak distribution, whereas quantitative signal intensity is more sensitive to assay technology. These results provide a practical interpretation rule: peak-overlap analysis is more appropriate for comparing CTCF peak locations across biological contexts, while signal-intensity analysis is better suited for evaluating quantitative assay differences. Therefore, CUT&Tag and ChIP-seq profiles should be compared using both representations, with the interpretation matched to the biological or technical question being asked.

## Discussion

In this study, we evaluated how experimental and analytical choices shape CUT&Tag and ChIP-seq profiling across sequencing depth, chromatin features, peak-calling strategies, and data representations. Our results show that chromatin profiling performance cannot be summarized by a single assay-level conclusion, such as whether CUT&Tag or ChIP-seq is globally better, or whether a fixed sequencing depth is sufficient. Instead, the appropriate experimental and analytical strategy depends on the target being profiled, the metric being used, and the question being asked. Promoter-associated H3K4me3 and CTCF showed useful signal recovery at relatively modest sequencing depth, whereas broader histone modifications continued to gain signal, peaks, and genomic coverage with deeper sequencing. For CTCF, assay-specific peaks included recurrent motif-supported groups as well as motif-free groups with distinct genomic localization patterns. Across a broader set of CTCF datasets, binary peak overlap mainly reflected cell-type-associated peak distribution, whereas quantitative signal intensity was more sensitive to assay technology. By analyzing representative target classes, including sequence-specific transcription factors and histone modifications with different genomic distributions, our results illustrate why profiling strategy needs to match the target being measured rather than being selected at the assay level alone. Together, these findings support a target-aware, metric-aware, and representation-aware framework for chromatin profiling study design.

There are several important boundaries to this analysis. First, the study was based on public datasets, which allowed us to compare many targets and analysis strategies but also introduced heterogeneity in protocol details, antibody performance, sequencing depth, read layout, and metadata completeness. Second, the histone modification depth analysis was mainly performed in K562 cells to reduce cell-type-related confounding, and additional cell types will be needed to test how general the mark-specific depth patterns are. Third, our transcription factor analyses were focused on CTCF. CTCF was useful for this analysis because it has a well-defined DNA-binding motif, relatively localized binding sites, and abundant public CUT&Tag and ChIP-seq datasets. However, CTCF is not representative of all transcription factors. Other factors may differ in binding strength, motif specificity, cofactor dependence, chromatin context, and sensitivity to antibody or protocol differences. Future analyses across additional transcription factors will be needed to test how general the CTCF-derived observations are. Similar analyses for histone modifications will require mark-specific criteria, because histone marks do not have sequence-specific motifs. Moreover, although we evaluated commonly used peak callers, additional caller settings and alternative quantitative approaches may change some peak-level results. For example, the higher FRiP values obtained with SICER2 for CTCF under our workflow support its use in the matched-depth analyses, but this result should be interpreted as readout- and workflow-dependent rather than as universal superiority for transcription factor peak calling.

Despite these limitations, our analysis provides several practical messages for chromatin profiling experiments. A fixed sequencing-depth recommendation is unlikely to work across targets. For narrow or focal signals, moderate sequencing depth may recover the main enrichment pattern, but deeper sequencing can still add additional peaks. For broad histone modifications, deeper sequencing is often needed to recover more complete genomic coverage. For CTCF, deeper sequencing can still recover additional motif-containing peaks even when FRiP changes little. When the goal is to recover more binding sites, the number and fraction of motif-containing peaks should therefore be considered alongside FRiP. FRiP, peak number, peak-covered genome length, motif support, and peak length describe different aspects of the data, and their relative importance depends on the intended readout. Peak caller choice should also be treated as part of the analysis design rather than as a minor technical detail, because it affects apparent data quality, peak structure, and cross-dataset similarity.

These observations also clarify how our analysis should be used for study design. The goal is not to select a universally best assay, sequencing depth, peak caller, or quality metric. Instead, these choices should be made together according to the target being profiled and the intended readout. For example, a design focused on recovering major enriched regions may require different depth and QC criteria from a design focused on comprehensive motif-supported peak discovery or quantitative signal comparison. In this sense, assay choice, sequencing depth, peak calling, quality control, and data representation are linked design variables rather than independent technical steps.

Our results also have implications for integrating CUT&Tag and ChIP-seq datasets. Cross-assay concordance depends on how the data are represented. Binary peak overlap mainly captured cell-type-associated CTCF peak distribution, whereas quantitative signal intensity was more sensitive to assay technology. Thus, peak overlap and signal intensity should not be treated as interchangeable measures of agreement. This representation dependence indicates that the choice between peak overlap and quantitative signal intensity is itself an analysis-design decision. Peak overlap is more appropriate when the question concerns whether similar genomic loci are detected, whereas signal intensity is more appropriate when the question concerns quantitative assay behavior or signal magnitude. In public-data-based studies, where CUT&Tag and ChIP-seq datasets are often integrated or compared because perfectly matched datasets are unavailable, discordant regions may reflect assay type, peak caller, data representation, or biological context. ChIP-seq should therefore be used as an important reference, but not as an assumption-free ground truth for evaluating newer assays.

Overall, this work reframes CUT&Tag and ChIP-seq analysis as a fit-for-purpose chromatin profiling design problem. The central question is not which assay is universally better, but which combination of assay, sequencing depth, peak caller, quality metric, and data representation best supports the target being profiled and the biological question being addressed. By connecting these experimental and analytical decisions in a common empirical framework, our study provides a practical basis for designing and interpreting genome-wide profiles of transcription factor binding and histone modifications.

## Supplementary Materials

**Figure S1**. Comparison of paired-end and pseudo single-end CTCF profiles. **Figure S2**. Effects of peak-calling strategy on CTCF peak properties. **Figure S3**. Peak length distributions at matched sequencing depths. **Figure S4**. Genomic associations of shared and assay-specific CTCF peak groups. **Figure S5**. Cross-dataset comparisons of CTCF profile similarity.

## Data Availability

All publicly available CUT&Tag and ChIP-seq datasets analyzed in this study were obtained from the Gene Expression Omnibus (GEO) and Sequence Read Archive (SRA).

Custom scripts used for data processing, peak calling, downsampling, statistical analysis, and downstream visualization are available at https://github.com/tmx1228/CUTTag-guidelines.

## Acknowledgments

We thank the members of the Zang laboratory for helpful discussions and feedback. We also thank the faculty, students, and researchers in the Department of Biochemistry and Molecular Genetics at the University of Virginia for their valuable suggestions and constructive feedback during departmental seminars and research presentations.

## Author Contributions

Conceptualization: M.T. and C.Z.; Methodology: M.T. and C.Z.; Data curation: M.T. and Q.C.; Formal analysis: M.T.; Software: M.T.; Visualization: M.T.; Writing – original draft: M.T.; Writing – review & editing: M.T., S.S.H., and C.Z.; Supervision: S.S.H. and C.Z.; Funding acquisition: C.Z.

