## Supplementary Material for "Data-driven guidelines for high-quality CUT&Tag experiments"

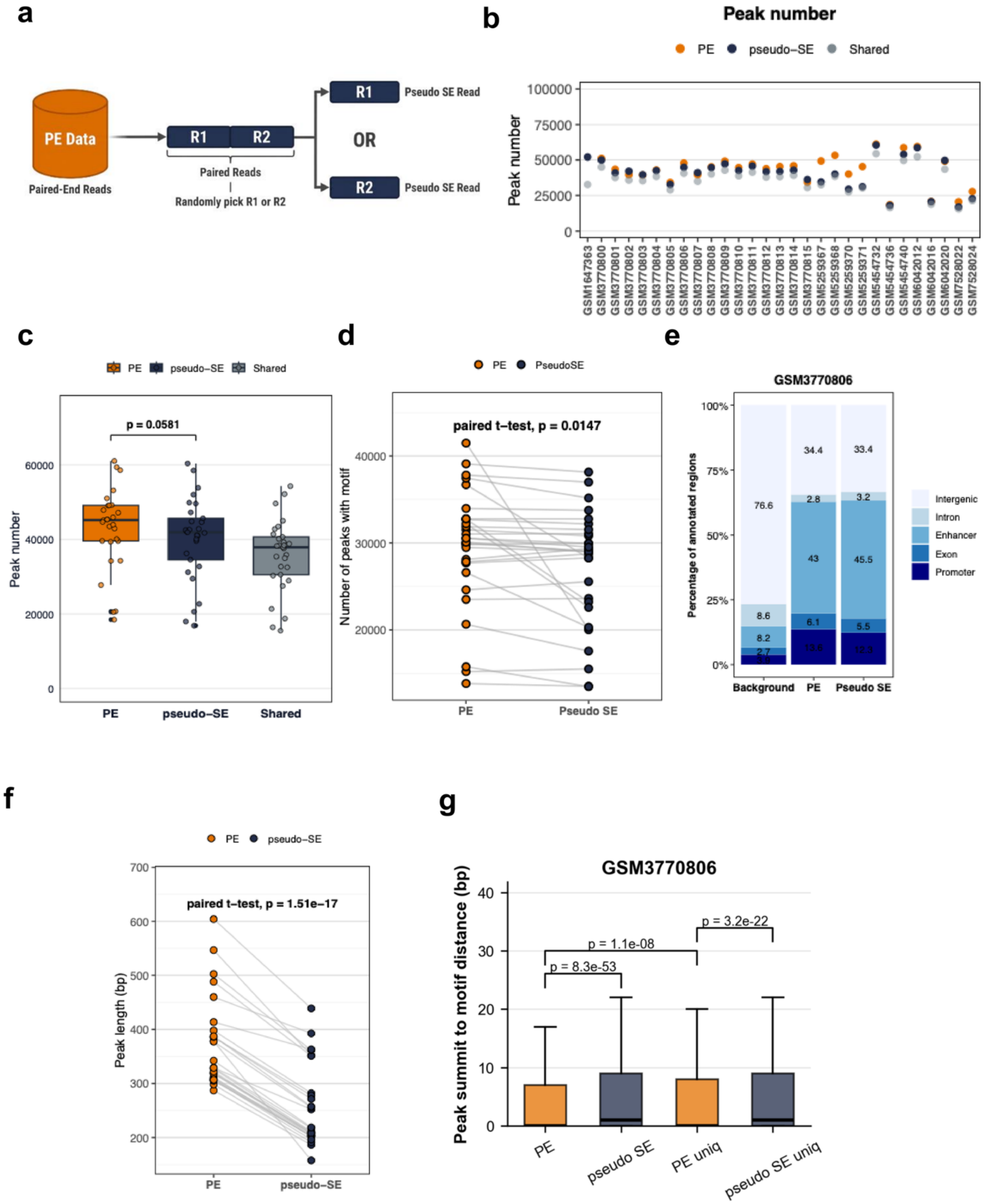


**Supplementary Figure S1. PE and pseudo-SE data are broadly comparable, although paired-end peaks are positioned closer to motifs.**
(**a**) Schematic illustration of pseudo-SE generation from paired-end (PE) K562 CTCF ChIP-seq data. For each paired read, either R1 or R2 was randomly selected to create a pseudo single-end

(pseudo-SE) dataset for downstream comparison with the original PE data.

(**b**) Peak numbers identified from PE, pseudo-SE, and shared peak sets across samples.

(**c**) Distribution of peak numbers for PE, pseudo-SE, and shared peaks across samples (paired t-test, $p = 0.0581$).

(**d**) Paired comparison of the number of peaks containing CTCF motifs in PE and pseudo-SE datasets. PE datasets contained slightly more motif-associated peaks than pseudo-SE datasets (paired t-test, $p = 0.0147$).

(**e**) Genomic annotation of PE and pseudo-SE peak sets for sample GSM3770806. Background indicates the proportion of the whole genome assigned to each genomic annotation category.

(**f**) Paired comparison of peak length between PE and pseudo-SE datasets. PE-derived peaks were significantly longer than pseudo-SE-derived peaks (paired t-test, $p = 1.51 \times 10^{-17}$).

(**g**) Distribution of distances from peak summits to CTCF motifs in sample GSM3770806 for the PE and pseudo-SE peak sets and their respective unique subsets. PE-unique and pseudo-SE-unique peaks were detected only in the PE or pseudo-SE peak set, respectively. Boxes indicate the interquartile range, center lines mark the median, whiskers extend to 1.5 × IQR, and p-values denote significance for the indicated pairwise comparisons. P-values were calculated using two-sided Mann–Whitney U tests comparing the distributions of peak summit-to-motif distances between the indicated groups.

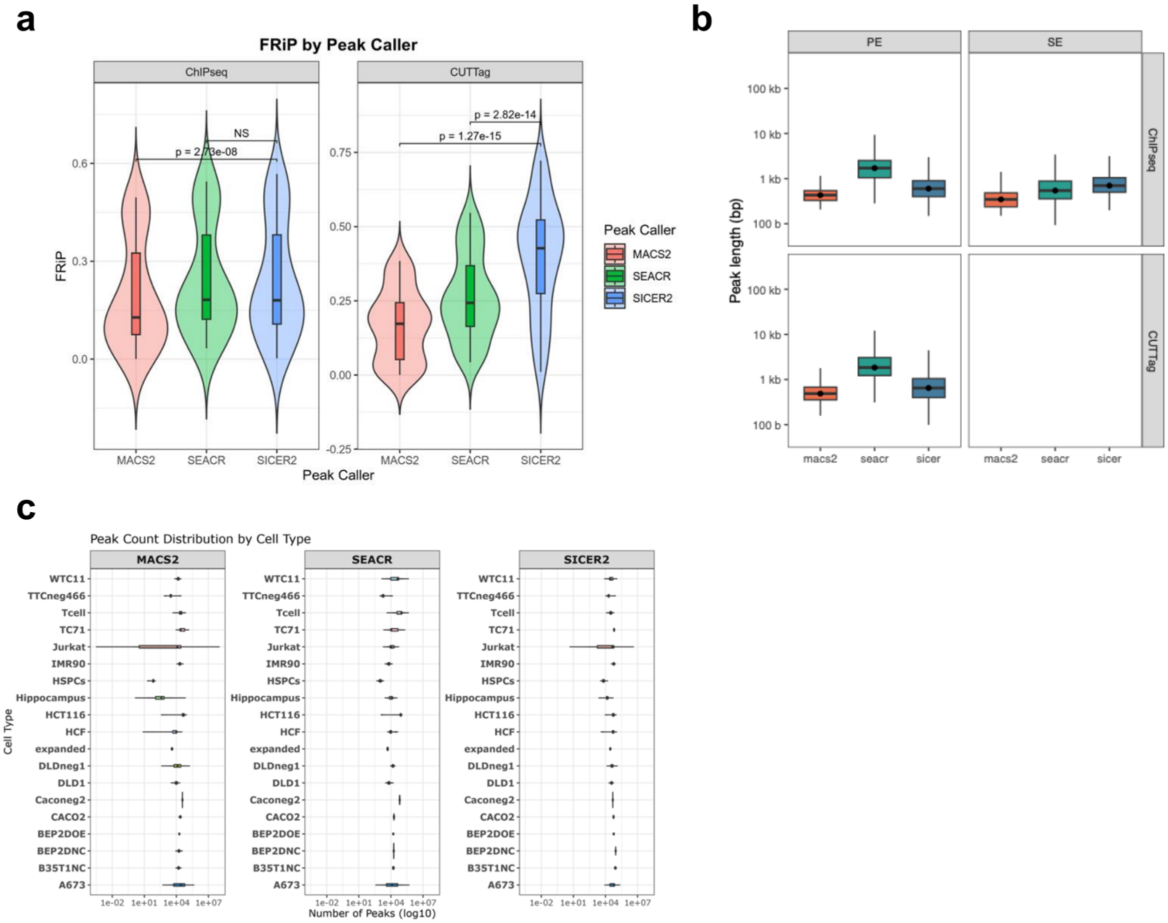



**Supplementary Figure S2. Peak-calling strategy affects CTCF peak representation.**

(**a**) FRiP score distributions for CTCF datasets analyzed with different peak callers (MACS2, SEACR, and SICER2) in ChIP-seq and CUT&Tag datasets.
(**b**) Distribution of CTCF peak lengths in paired-end (PE) and single-end (SE) datasets, stratified by peak caller.
(**c**) Distribution of CTCF peak numbers across cell types for peaks identified by different peak callers. Peak counts are shown on a log scale.

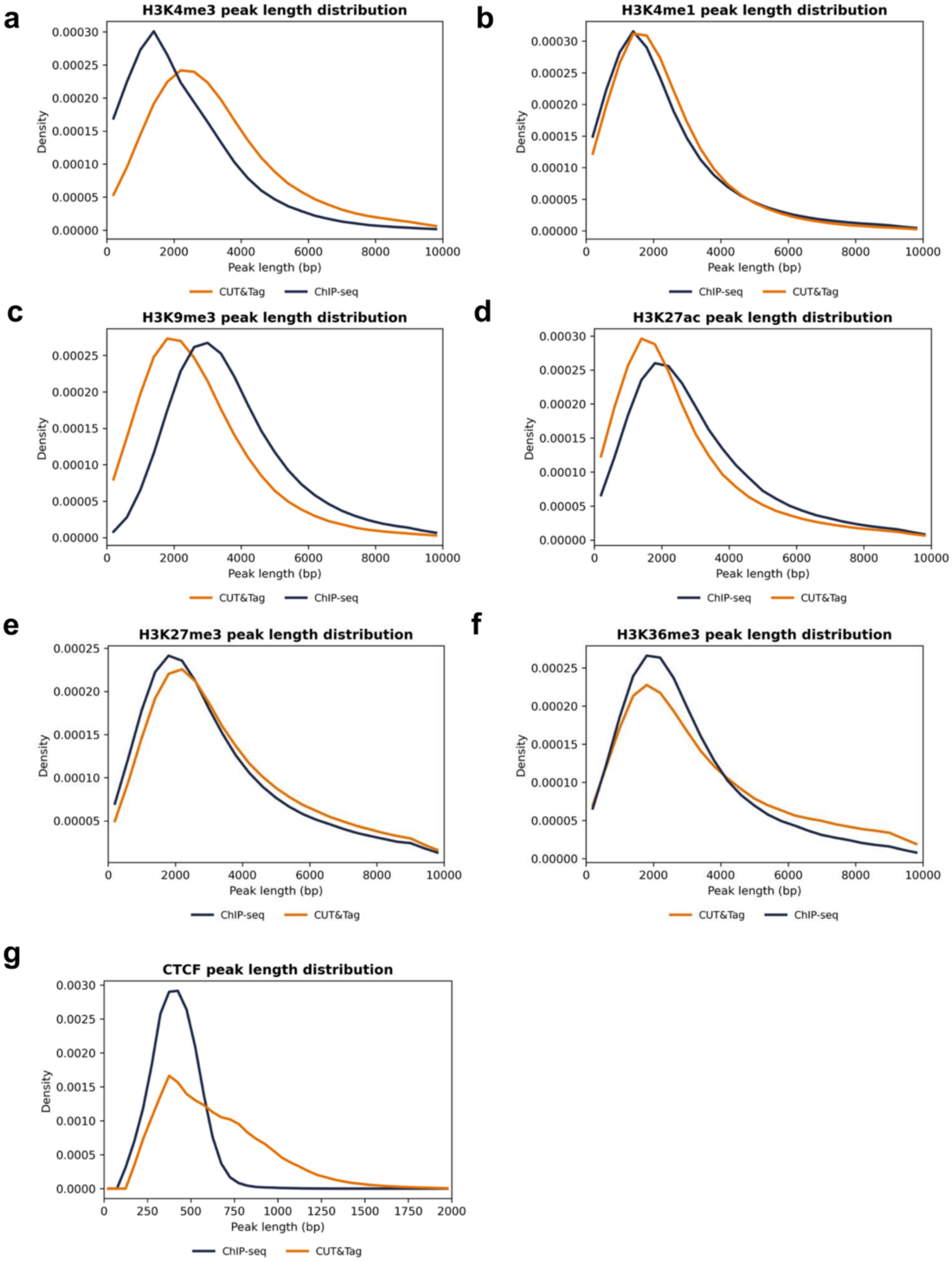


**Supplementary Figure S3. Peak length distributions of CUT&Tag and ChIP-seq at matched sequencing depth for each factor.**
Peak length density distributions were compared between CUT&Tag and ChIP-seq using datasets randomly down sampled to the same read depth. (**a–f**) Histone modification datasets in K562 cells, including H3K4me3, H3K4me1, H3K9me3, H3K27ac, H3K27me3, and H3K36me3. Histone modification peaks were called using SICER2. (**g**) CTCF datasets in K562 cells. CTCF peaks were called using MACS2 narrow peak calling.

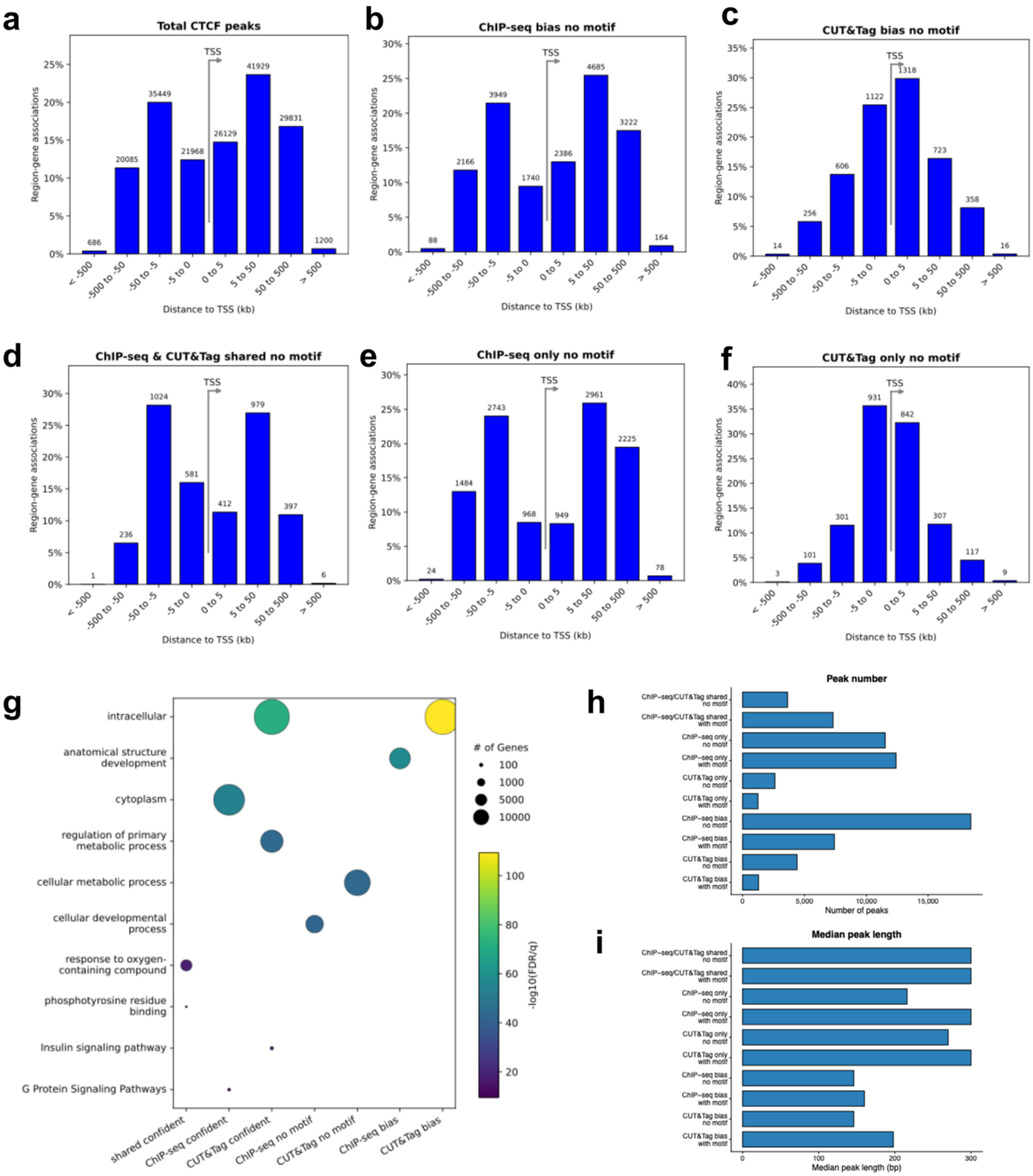


**Supplementary Figure S4. Genomic association patterns of shared and assay-specific CTCF peak groups.**
(**a–f**) Distribution of CTCF peak-associated genes relative to transcription start sites (TSSs). Bars show the percentage of region-gene associations within each distance bin, and numbers above bars indicate the number of associations in each bin. Distances are grouped from distal upstream regions to distal downstream regions. Panels show total CTCF peaks (**a**), ChIP-seq bias no-motif peaks (**b**), CUT&Tag bias no-motif peaks (**c**), shared CUT&Tag/ChIP-seq no-motif peaks (**d**), ChIP-seq-only no-motif peaks (**e**), and CUT&Tag-only no-motif peaks (**f**). (**g**) Gene Ontology

enrichment analysis of genes associated with grouped peaks. Grouped peaks are defined in Fig. 5 c, d. Dot size indicates the number of associated genes, and color indicates enrichment significance. (**h**) Peak numbers for classified CTCF peak groups, including shared, assay-specific, motif-containing, no-motif, and bias-associated groups. (**i**) Median peak length of classified CTCF peak groups. Bars show the median genomic length of peaks in each group.

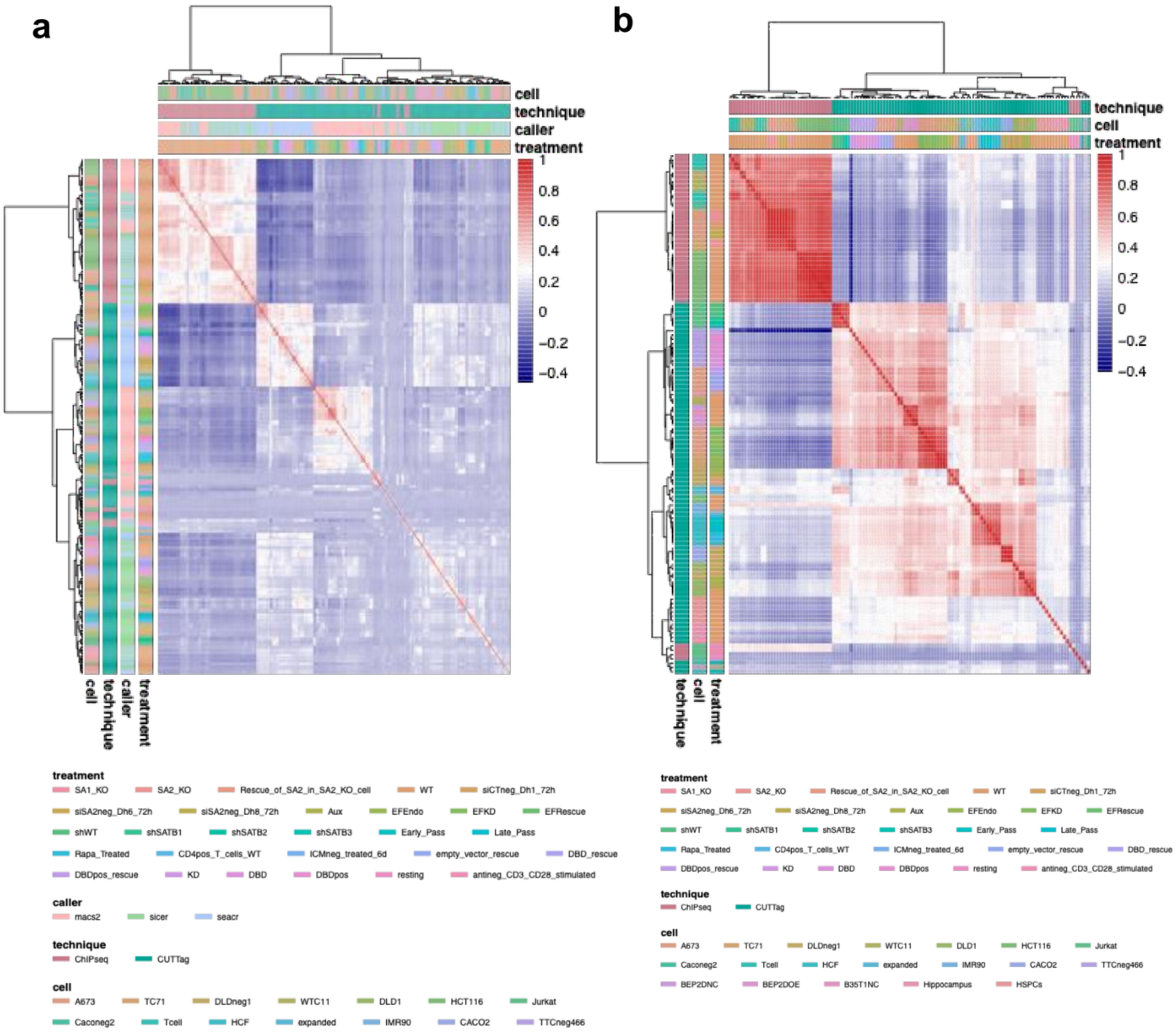


**Supplementary Figure S5. Additional comparisons of global CTCF similarity structure across CUT&Tag and ChIP-seq datasets.**

(**a**) Hierarchical clustering heatmap of pairwise CTCF peak distribution similarity across all datasets. Similarity was calculated from binary overlap calls across the top 50,000 merged union peak regions with highest variance, and samples are annotated by cell type, experimental technique, peak caller, and treatment group.

(**b**) Hierarchical clustering heatmap of pairwise CTCF peak intensity similarity across all datasets. Similarity was calculated from signal enrichment across the top 50,000 merged union peak regions with highest variance, and samples are annotated by experimental technique, cell type, and treatment group.
